# Public biological resources as local columnar databases for AI agents

**DOI:** 10.64898/2026.11.30.770119

**Authors:** Matthias Mann, Kathrin Korff, Katherine G. Madden, Caroline A. M. Weiss

## Abstract

Public biological resources cover nearly all genes but are mostly consulted one entry at a time. Agents built on large language models can write and run code for a scientist, yet reach a resource through interfaces built for single requests and lack the knowledge needed to interpret its data. A resource becomes usable by an agent when it is downloaded once into a local columnar database and accompanied by a short skill file that carries resource-specific knowledge. For the Human Protein Atlas, the database holds 12.4 million rows in 295 MB, is built in 25 s and answers queries across all genes in milliseconds. This knowledge, of tissue biology and of the data set itself, improves the interpretation. Within minutes, the agent outlined where α-synuclein occurs across the human body and found its plasma signal consistent with carry-over from blood cells. In ongoing work on hepatocellular carcinoma, it related proteins that differ between tissue regions to cell types. A pan-cancer tumor proteome prepared in the same way was queried together with it in milliseconds.

## Introduction

Where a protein is expressed, in which tissue, in which cell type and at what concentration in blood, is a recurring question in biology and medicine. The Human Protein Atlas (HPA) has built a resource to answer all these questions at once (Uhlén et al, 2015). It combines, among other data, comprehensive antibody staining, RNA sequencing (RNA-seq) and mass spectrometry (MS) data at the tissue level as well as plasma protein levels measured by MS, immunoassays and proximity extension assays (Karlsson et al, 2021; Bueno Álvez et al, 2025). Since version 25.1 it also contains the proteomes of 27 cell types obtained by Deep Visual Proteomics (DVP) and of their matched bulk tissues (Mund et al, 2022; preprint: Weiss et al, 2026). Like most public resources, the HPA is mainly consulted one gene page at a time. Questions across all genes, all cell types or several resources could be answered from the same data, but they require downloads, scripts and familiarity with the tables, and are therefore rarely asked.

Artificial intelligence (AI) agents that write and execute code can now carry out such analyses for a scientist (Boiko et al, 2023; Gao et al, 2024; Lobentanzer et al, 2025; preprint: Huang et al, 2025; Skowronek et al, 2026). Without preparation, however, an agent relies on web pages designed for human readers, programmatic interfaces queried one request at a time (Jin et al, 2024) or downloads repeated in every session, all too slow for queries over the whole resource. Moreover, owing to the inherent complexity of biology and of its measurements, interpreting the data sometimes requires knowledge that experts in the field have but the agent lacks. Without it, the agent may, for instance, interpret a missing value as absence or a high intensity in a blood-rich sample as expression.

We describe a simple way to make such a resource locally usable by an agent. The resource is downloaded once into a single file of the columnar database DuckDB on the user’s computer (Raasveldt & Mühleisen, 2019). It is accompanied by a skill, a short text file that the agent loads when the topic arises, which describes the tables and provides additional information useful for interpreting the data (Fig 1A). A typical question starts from the user’s own experiment, for example a set of proteins upregulated in a volcano plot, and asks what these proteins have in common, such as a cell type or tissue of origin. After the download no server, account or network connection is required, and queries over the entire resource return in milliseconds. We implemented this for the HPA, including the already incorporated cell type and tissue proteomes of our laboratory, and released it as a skill for Claude Code (https://github.com/MannLabs/protein-atlas-skill; doi:10.5281/zenodo.24583185). The applications below were run with Claude Code, but any agent that can read a text file and run a script can use the skill. The same approach applies to other tabular resources, for example interaction networks such as STRING or catalogs of genomic variation such as gnomAD and ClinVar (Landrum et al, 2018; Szklarczyk et al, 2023; Chen et al, 2024). However, each requires its own skill file, because the knowledge needed is specific to the data.

**Figure 1.**
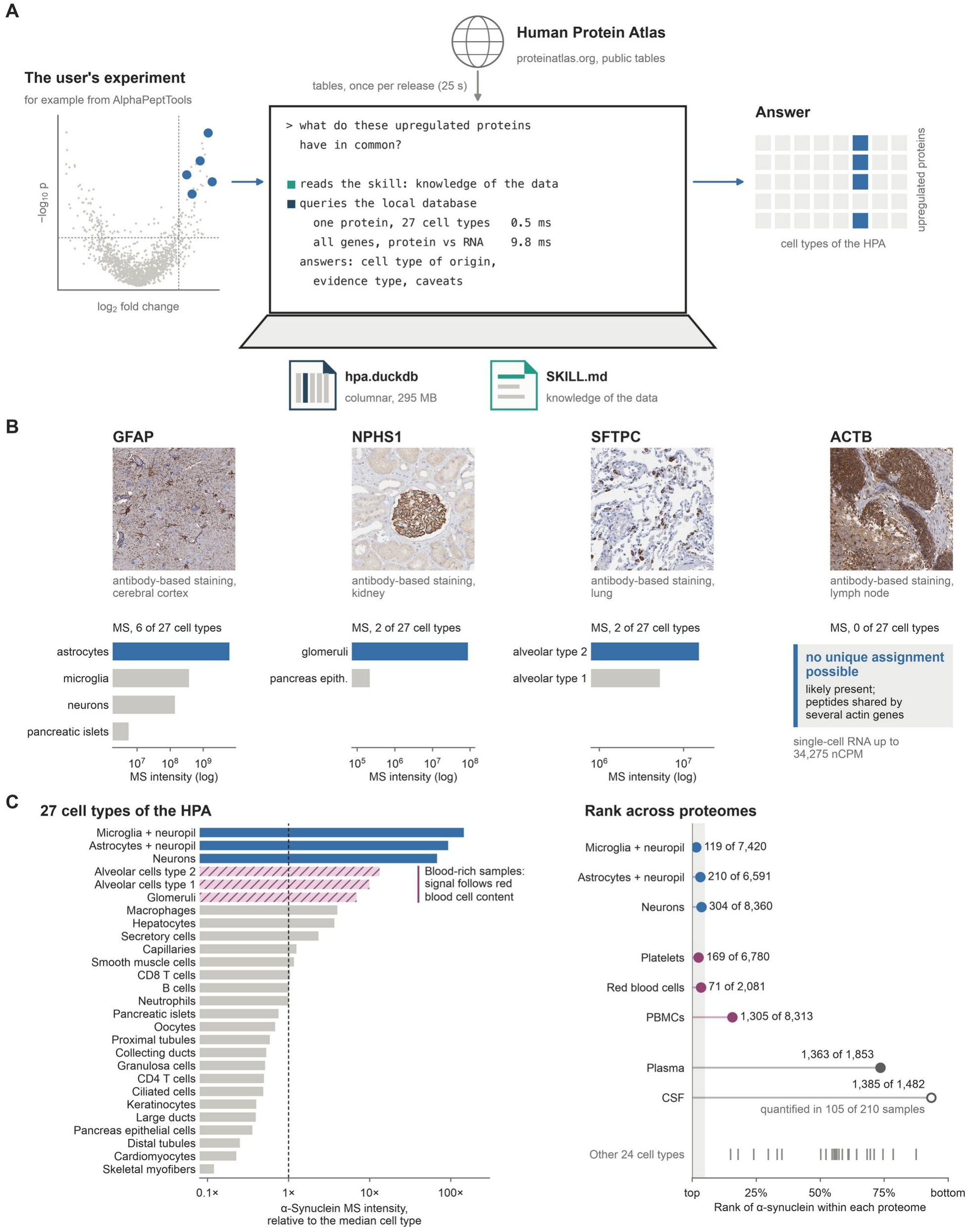
A public resource as a local columnar database with a skill file. (A) The approach for a typical question. The user’s analysis, for example with AlphaPeptTools, yields a set of upregulated proteins, and the user asks what they have in common. A snapshot script has downloaded the tables of the public resource once into a single DuckDB file on the user’s computer. The skill provides the knowledge needed to interpret the data. The agent queries the local file in milliseconds (query times from Appendix Table S1) and answers with the shared cell type of origin, the type of evidence and the caveats. The volcano plot is a sketch and shows no data. (B) Four proteins with an antibody-based staining image of the HPA (top, linked from proteinatlas.org, version 26.0, CC BY 4.0) and the MS intensity in the cell types with the highest values (bottom, from the local file, log scale). Blue, the expected cell type. ACTB has no MS value because its peptides are shared by several actin genes and the protein group was excluded as not gene-resolved; the flag shows how the agent reports such proteins. Its single-cell RNA level is given in nCPM (normalized counts per million). (C) α-Synuclein across 27 cell types and in blood cells, plasma and CSF. Left, MS intensity of α-synuclein in each cell type of the cell type-resolved proteome (preprint: Weiss et al, 2026) relative to the median cell type (one data set, one donor, version 26.0 of the HPA). Blue, brain cell types; microglia and astrocyte samples include neuropil. Hatched, blood-rich samples in which the signal follows the red blood cell content. Right, rank of α-synuclein within each proteome, from the top, with the rank and the number of quantified proteins given next to each point. Shaded, top 5% of each proteome. Plum, blood cells (PBMCs, peripheral blood mononuclear cells). Dark gray, plasma and CSF. Gray ticks, the other 24 cell types of the cell type-resolved proteome. Blood fractions measured without enrichment (Korff et al, 2025). CSF, median over 210 samples (Bader et al, 2020), α-synuclein quantified in 105.

## Results and Discussion

### A local snapshot of the HPA

The package consists of three scripts and two text files. The first script downloads 18 tables of the HPA (listed in Methods) into one DuckDB file and records the source, version and row count of each table. For version 26.0 this yielded 12,353,516 rows in 295 MB, built in 25 s on a laptop. The images of the HPA, which amount to terabytes, are not copied. When a staining pattern matters, the agent obtains the link to the image from the entry of the gene on proteinatlas.org and shows it next to the MS values from the local file (Fig 1B). The second script answers common questions and accepts any SQL query. A third estimates the blood content of each cell type analyzed by DVP. DuckDB stores data by column and runs within the calling process, so that queries touching every gene are answered in milliseconds (Appendix Table S1). The profile of one protein across all cell types took 0.5 ms, the rank correlation of protein against RNA for each of 13,489 genes 9.8 ms, and a join of 3.1 million single-cell RNA values to the proteomics table 13.4 ms. Because no request leaves the computer, the agent can test several formulations of a question, check a result against a control and rank all genes in less time than a web page takes to load. Each number is reported with the query that produced it.

### Knowledge of the data in the skill file

The skill file provides background knowledge on the data. It was compiled from the generation of the data and from the experience of its users, and this knowledge is publicly documented in the Methods and Details sections of the HPA website (Appendix Table S2). For example, because MS has a detection limit, a missing value can indicate that a protein is below this limit rather than absent. It is reported as “not detected in these data”, together with the number of cell types in which the protein was found. Protein groups that could not be mapped uniquely to one Ensembl gene, 195 in the cell type-resolved proteome (preprint: Weiss et al, 2026), were excluded from the HPA. This way, each UniProt entry maps to exactly one Ensembl gene, avoiding ambiguous assignments. As a result, actins, most histones, ubiquitin and calmodulin have no MS value, although they are among the most abundant proteins of every cell (Fig 1B). For these protein families, the agent reports that they are likely present but not uniquely identifiable, rather than absent. Moreover, the skill informs the agent about the nature of DVP. In contrast to dissociation-based techniques, which can yield pure cell types, DVP works within native tissue, so that each cell type is enriched rather than isolated in pure form. The agent also accounts for the inherent biology of the sampled structures, such as their differing blood content. Red blood cell proteins are 19-fold above the median in alveolar cell types and 7.1-fold in glomeruli, both highly vascularized. A red blood cell or plasma protein enriched there can therefore reflect blood rather than expression by these cells, and the agent flags these cases. Finally, the data derive from one donor, and intensities of different data sets are not directly comparable, because instruments, workflows and depth differ.

The skill uses the current version 26.0 of the HPA, whereas the cell type-resolved proteome was analyzed on version 25.1 (preprint: Weiss et al, 2026), and the skill states this whenever its numbers are compared with those of the study.

### α-Synuclein in blood cells, plasma and cerebrospinal fluid

We applied the skill to a question from ongoing work on α-synuclein, which is studied in plasma and cerebrospinal fluid (CSF) as a biomarker of Parkinson’s disease. The question was how much of the α-synuclein measured in plasma originates from blood cells, such as platelets and red blood cells, rather than from the brain. The agent combined the HPA with two published proteomic data sets, of blood fractions measured without enrichment (Korff et al, 2025) and of 210 CSF samples from a study of Alzheimer’s disease (Bader et al, 2020). In the cell type-resolved proteome (preprint: Weiss et al, 2026), α-synuclein was detected in all 27 cell types, with 86% of the summed signal in the three brain samples (neurons, microglia and astrocytes), where it ranked among the top 2 to 4% of proteins (Fig 1C). Outside the brain the signal followed the red blood cell content (Spearman 0.84 with red blood cell marker proteins across 24 cell types). As described above, the skill flags that a high signal in blood-rich samples can reflect blood rather than expression, which prompted the agent to test this relationship. This included the alveolar cells, which were sampled from the highly vascularized lung, and the glomeruli, which contain capillaries (Fig 1C, hatched). Because intensities of different data sets are not directly comparable, the agent compared the rank of α-synuclein within each proteome. It ranked in the top 3% in platelets and red blood cells, as high as in brain cells. In contrast, it ranked in the bottom 26% in plasma and the bottom 7% in CSF, where it was quantified in only 105 of 210 samples. The agent then predicted the α-synuclein signal in plasma from platelet and red blood cell marker proteins in plasma. For this, it used the ratio of α-synuclein to these markers in the pure fractions of the same data set. The predictions reached 94% (platelets) and 95% (red blood cells) of the measured signal. Plasma α-synuclein is therefore consistent with carry-over from blood cells, in agreement with red blood cells as its main source in blood (Barbour et al, 2008). This makes careful pre-analytics and a blood cell reference essential for plasma biomarker studies. The analysis required two prompts and about 9.5 minutes, including about 30 s to build the snapshot (Appendix Table S3).

### Cell type context for regions of hepatocellular carcinoma tissue

In a second application, from ongoing work on hepatocellular carcinoma, the HPA provides context for the user’s own data. A region-based DVP data set from tissue microarrays separates parenchymal and fibrotic regions but does not resolve cell types. For the proteins that differ between the two region types, the agent reads the cell type information from the local file and reports how these proteins are distributed across cell types. Each assignment is reported separately for MS values, RNA-seq values and antibody staining, so that the user sees which findings are supported by independent types of evidence and which rest on one alone. The analysis required three prompts and ran in about 11 minutes (Appendix Table S4). Such an application also marks the scope of the skill. It governs the use of the resource but not the analysis of the user’s data, such as statistical testing at the level of patients or the choice of markers that are not shared between cell types. Analytical choices of this kind remain with the user.

These analysis steps belong to the analysis software, which is used alongside the resource skill rather than merged with it. In our laboratory this is AlphaPeptTools, an open Python package for the downstream analysis of proteomics data that does not depend on any AI agent (preprint: Brennsteiner et al, 2026) (https://github.com/MannLabs/alphapepttools). An agent, however, can use it to normalize the data and to test for differential abundance at the level of patients, and a skill file for the package can carry its conventions in the same way as the resource skill carries the knowledge of the HPA. The proteins that this test finds upregulated can then be interpreted with the resource skill described here by matching them to the HPA by gene identifier. Because DuckDB can query a table held in the memory of the same Python process, this join is a query against the local file (Fig 1A). Each tool thus remains usable without the agent, and the agent connects them.

### Extension to a second public resource

The approach is not specific to the HPA. The harmonized pan-cancer proteomes of the Clinical Proteomic Tumor Analysis Consortium (CPTAC) (Li et al, 2023), 14.5 million values for 1,026 tumors and 523 adjacent normal samples, were written in a compatible format into a second file of 179 MB in 6 s. A query across both files, which asked how proteins specific to a normal cell type of an organ change in the tumors of that organ, returned in 8 ms. Of 55 proteins specific to the proximal tubule, 51% were more than two-fold lower in clear cell renal carcinoma, whereas the distribution of all proteins was not shifted (Fig EV1). For these bulk data, obtained by isobaric labeling, only the database has been built, and their skill file has not yet been written.

### Limitations and outlook

Preparing a resource in this way requires little effort, most of which consists of writing down what the data producers already know. Resource providers could therefore publish a snapshot script and a skill file with each release. We distribute scripts rather than data, so that users obtain each resource from its source, rebuild the snapshot for each release and cite the publications that the skill names.

The skill improves as it is used. One limitation identified in use is that the cell types and tissues covered by the different technologies of the HPA are not entirely matched. Single-cell RNA-seq, for instance, covers many more cell types than DVP. “Not detected” in one layer can therefore mean that a cell type was not sampled or not annotated, rather than measured without signal. A table that lists for each cell type the layers that contain it is planned, so that the agent can tie its interpretation to it in the same way as it treats the blood content of a sample.

The applications described here demonstrate feasibility but do not measure accuracy. A systematic comparison of agents with and without the skill, on questions with answers fixed in advance, is in progress. It has to score the use of the resource separately from the analysis of the user’s own data. Each further resource has tables and caveats of its own, and we therefore propose one snapshot and one skill per resource rather than a single interface to all of them. When agents can query an entire resource locally and know its caveats, the questions asked of it can be as broad as the data allow, while the interpretation remains with the scientist.

## Methods

### Snapshot

`hpa_snapshot.py` downloaded 18 tables from the download page of the HPA (version 26.0) and loaded them into DuckDB (version 2.0.0) with automatic type detection. The tables are the cell type proteome with its cell type annotations, group data and sample data (`dvp_cell_type`, `dvp_cell_types`, `dvp_cell_type_group_data`, `dvp_cell_type_group_cell_type_groups`, `dvp_sample_data`), the tissue proteome with its tissue annotations and sample data (`ms_tissue`,`ms_tissue_tissues`,`ms_tissue_sample_data`), RNA in tissues and single cell types (`rna_tissue_consensus`,`rna_tissue_hpa`,`rna_single_cell_type`,`rna_single_cell_type_group`), antibody staining in normal tissues (`normal_ihc_data`), subcellular location (`subcellular_location`), blood concentrations measured by MS and by immunoassays (`blood_ms_concentration`, `blood_immunoassay_concentration`), the CPTAC cancer proteomes (`cancer_cptac`) and the gene summary table (`proteinatlas`). A table `_meta` records the source address, the version, the download time and the row count of each table. Images are not downloaded.

### Skill

A Markdown file in the format that Claude Code loads as a skill (`SKILL.md`), with a table reference in a second file (`references/tables.md`). The query script `hpa.py` offers the commands `info`, `gene`, `profile`, `enriched`, `compare` and `sql`, and `careful.py` computes the blood content index per cell type.

### Excluded protein groups

As in the cell type-resolved proteome (preprint: Weiss et al, 2026), the mapping of protein groups to genes is based on Ensembl, as agreed with the HPA. Protein groups that could not be mapped uniquely to one gene (195) are not in the HPA. Some UniProt entries without an Ensembl gene were lost in this mapping, and vice versa.

### Version of the HPA

The snapshot was built from version 26.0. The cell type-resolved proteome was analyzed on version 25.1 (preprint: Weiss et al, 2026). Reference values in the skill were computed on 26.0 and can differ from the study in detail.

### Timing

Median of seven runs after one warm-up run, read-only connection, Apple M5 Max laptop (`code/timing.py`). Times of the applications were measured by the users on their own computers and include Python start-up where stated.

### α-Synuclein

Run with version 26.0 of the HPA. Commands `hpa.py gene SNCA`, `hpa.py profile SNCA` for the cell type and tissue data, and `careful.py` for the blood content index per cell type, plus SQL on the snapshot. The blood fraction data set (plasma, platelets, red blood cells and peripheral blood mononuclear cells, measured without enrichment; Dataset EV1, columns “Neat”) (Korff et al, 2025) and the CSF data set (Dataset EV1, 210 runs from a study of Alzheimer’s disease, values marked “Filtered” treated as not quantified) (Bader et al, 2020) were read from their published tables. Ranks are given as percent from the top of all proteins detected in each proteome. The commands and query times are listed in Appendix Table S3. The scripts were run in a Python environment containing DuckDB.

### Hepatocellular carcinoma

Run with version 26.0 of the HPA. Log2 fold-changes from a limma moderated t-test (empirical Bayes; `diff_exp_ebayes` of AlphaPeptTools) with tissue microarray core as a covariate, and Benjamini–Hochberg adjusted p-values (q-values), were provided by the user for proteins measured in at least 50% of samples in both regions. Proteins with a q-value below 0.05 were considered significant. For the proteins significantly higher in hepatocyte regions and for those significantly higher in fibrotic regions, the agent reported the percent of proteins assigned to each cell type. Each protein was assigned two cell types, one per data set, the cell type with its highest intensity among the 27 cell types of the cell type-resolved proteome and the cell type with its highest nCPM in the single-cell RNA data of the HPA. In addition, the agent reported the percent of proteins at each antibody staining level (High, Medium, Low, Not detected) in liver hepatocytes and in liver cholangiocytes, taking the strongest level recorded for each gene in the antibody staining data of the HPA and pooling all antibody reliability scores (Enhanced, Supported, Approved, Uncertain). Protein groups were mapped to Ensembl genes through their UniProt accessions (isoform suffix removed) and the gene summary table of the HPA. Groups matching more than one gene were reported as not gene-resolved; groups matching no gene, and proteins without a value in a data set, as not annotated. The mapping and the lookups per gene in the cell type-resolved proteome, the single-cell RNA data and the antibody staining data were run as a single SQL query on the snapshot (common table expressions left-joined on the Ensembl gene identifier) by the script `de_hpa_annotation.py`. `hpa.py info` was run for the snapshot version. `careful.py` was run for the blood content index per cell type, which did not enter the assignment. Skill commands were run within the analysis process, so the reported times exclude uv and Python start-up. The commands and query times are listed in Appendix Table S4. Results from this data set are not reported here.

### CPTAC

The archive `Proteome_BCM_GENCODE_v34_harmonized_v1.zip` (Li et al, 2023) was obtained from the CPTAC Pan-Cancer page of the Proteomic Data Commons. Log2 abundance tables per gene and case were reshaped to a long table (`code/cptac_snapshot.py`). Proteins were called specific to a cell type when their intensity in that cell type of the cell type-resolved proteome was at least five-fold above every other cell type. For each, the median difference between tumor and adjacent normal tissue was taken per cancer type; cancer types with fewer than 20 tumors or 10 normal samples were excluded (`code/cross_query.py`).

### Figure

Fig 1 was drawn with matplotlib from the local snapshot, the published tables and the antibody images of the HPA (`code/make_fig1_v16.py`). The volcano plot in Fig 1A is a sketch drawn from random numbers and shows no data. Fig EV1 was drawn from the two local files with the queries described above (`code/make_figEV1_v11.py`).

### Use of AI tools

The skill file, the snapshot and query scripts and the figure scripts were written with Claude Code (Anthropic), using the models Claude Fable 5.2 and Claude Opus 5.5, under the direction of the authors. The applications described in Results and Discussion were run with Claude Code, which wrote and executed the queries; their outputs were checked against the snapshot by the authors. The first draft of the text was written with Claude Code from the authors’ results and notes and was revised by the authors. The authors checked all code, numbers, references and text and take full responsibility for the content.

## Data availability

This study includes no data deposited in external repositories. The computer code produced in this study is available as follows:

- Skill file, snapshot script, query script and blood content script: GitHub (https://github.com/MannLabs/protein-atlas-skill), archived at Zenodo, version 1.0.1 doi:10.5281/zenodo.24635175 (https://doi.org/10.5281/zenodo.24635175), all versions doi:10.5281/zenodo.24583185; Apache 2.0 license. The repository contains no data.
- Figure scripts: GitHub (https://github.com/MannLabs/protein-atlas-skill), `folder paper`.

The hepatocellular carcinoma data set is part of ongoing work and is not yet public; no results from it are reported here. All other data analyzed are public: the Human Protein Atlas version 26.0 (https://www.proteinatlas.org, CC BY 4.0), the blood fraction and CSF proteomes (Korff et al, 2025; Bader et al, 2020) and the CPTAC pan-cancer proteomes (Li et al, 2023).

## Acknowledgements

We thank Magnus Schwörer for testing the installation of the skill and Mathias Uhlén and the Human Protein Atlas team for making their data openly available. This study was supported by the Max Planck Society for the Advancement of Science.

## Expanded View Figure legends

**Figure EV1.**
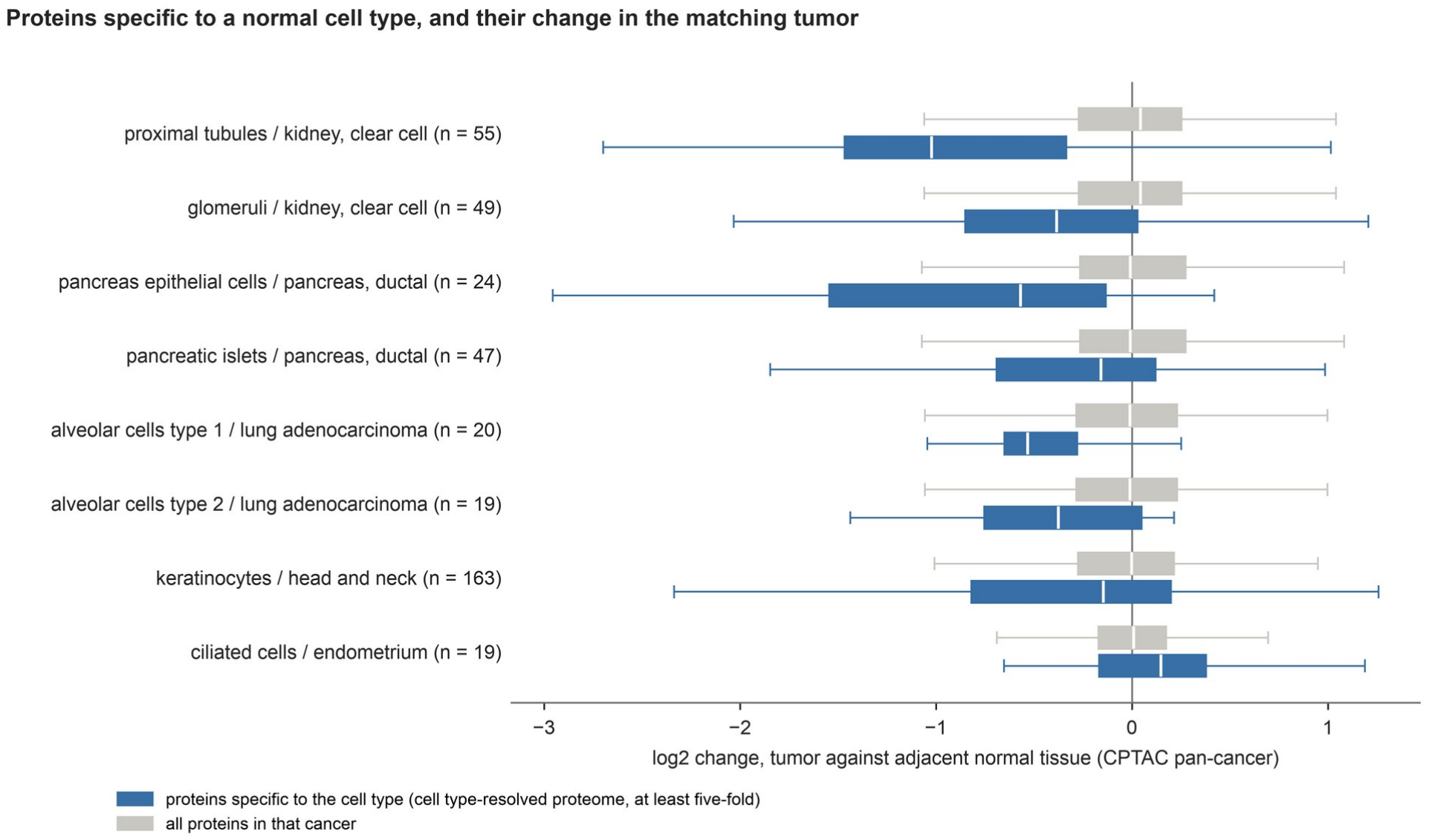
Proteins specific to a normal cell type and their change in the matching tumor. Blue, proteins at least five-fold specific to the cell type in the cell type-resolved proteome (preprint: Weiss et al, 2026). Gray, all proteins measured in that cancer. Boxes show the quartiles of the log2 difference between tumor and adjacent normal tissue in the CPTAC pan-cancer data (Li et al, 2023).

## Appendix

**Appendix Table S1.** Query times on the local snapshot (HPA version 26.0, Apple M5 Max)

| Question | Rows returned | Median time |
|---|---|---|
| One protein across all cell types | 27 | 0.5 ms |
| Rank correlation of protein against RNA, per gene | 13,489 | 9.8 ms |
| Proteins at least five-fold enriched in one cell type | 1,207 | 6.0 ms |
| Join of 3.1 million single-cell RNA values to the MS table | 1 | 13.4 ms |
| Cell type-specific proteins and their change in the matching tumor, across both snapshots | 8 pairs | 8 ms |

**Appendix Table S2.** What the skill tells the agent.

| Topic | What the skill tells the agent | Background |
|---|---|---|
| Types of evidence | Name MS, RNA or antibody with every statement, and the antibody’s reliability | Agreement of antibody staining with MS depends on antibody reliability (preprint: Weiss et al, 2026) |
| Missing values | Say “not detected in these data” and give the number of cell types that detected it | MS detection limit |
| Multi-gene protein groups | Actins, most histones, ubiquitin, calmodulin are “excluded as not gene-resolved”, never absent | 195 groups excluded in the cell type-resolved proteome (preprint: Weiss et al, 2026) |
| Blood in the sample | Plasma and red blood cell proteins enriched in blood-rich cell types more likely reflect blood than expression | Red blood cell proteins 19-fold (alveolar cells) and 7.1-fold (glomeruli) above the median; plasma proteins 5.9-fold and 3.9-fold |
| One donor | Replicates are technical | Cell type-resolved proteome (preprint: Weiss et al, 2026) |
| Intensities across data sets | Compare within one data set only | Different instruments, workflows and depth |
| Version of the HPA | State the version; the cell type-resolved proteome was analyzed on 25.1 | Numbers can differ in detail between versions |
| Small intestine | Antibody annotation “small intestine” corresponds to ileum and jejunum of the MS data | As in the cell type-resolved proteome (preprint: Weiss et al, 2026) |
| Images | Not in the snapshot; link from the gene’s entry on proteinatlas.org | Image collection far larger than the tables |

**Appendix Table S3.**
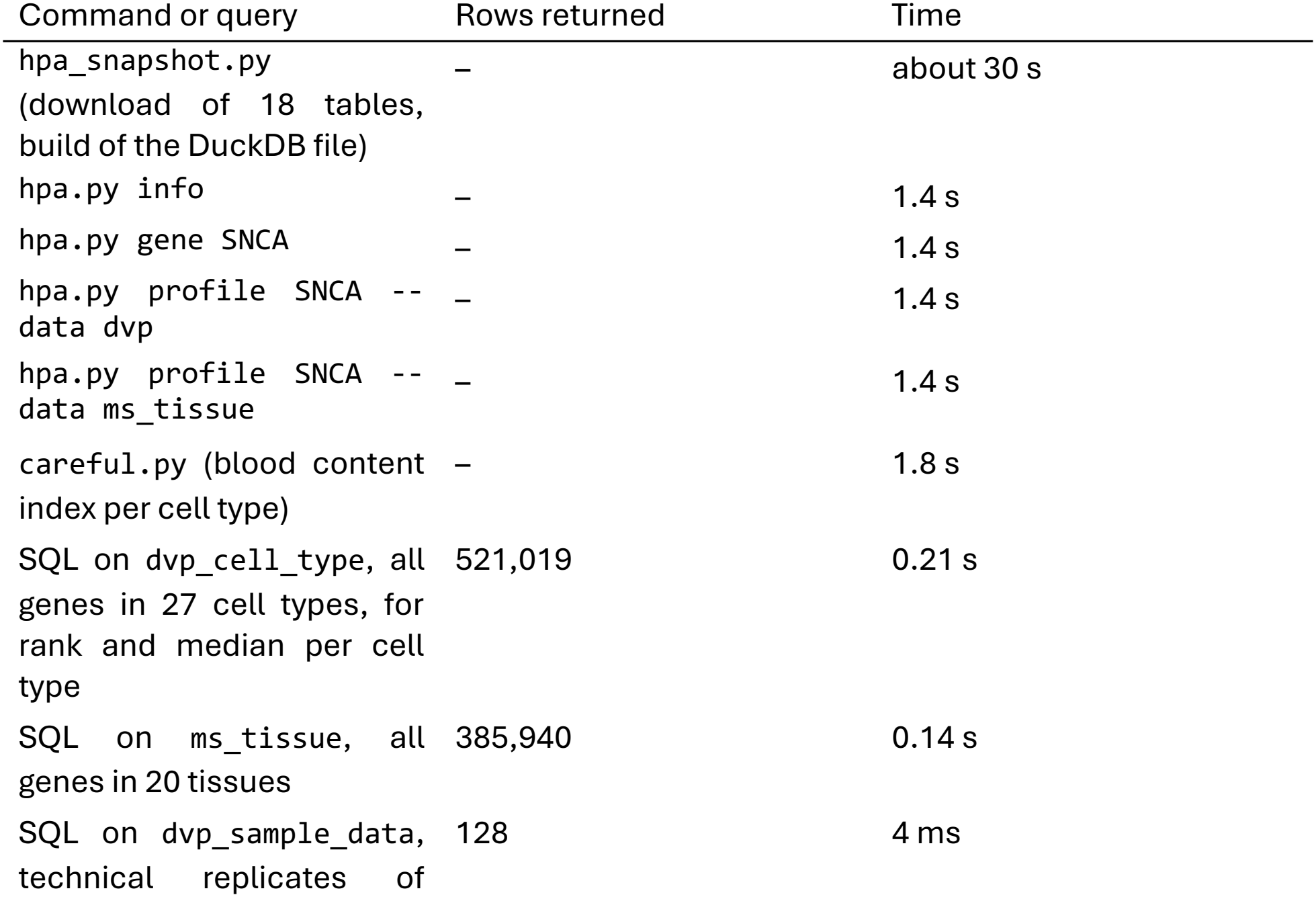
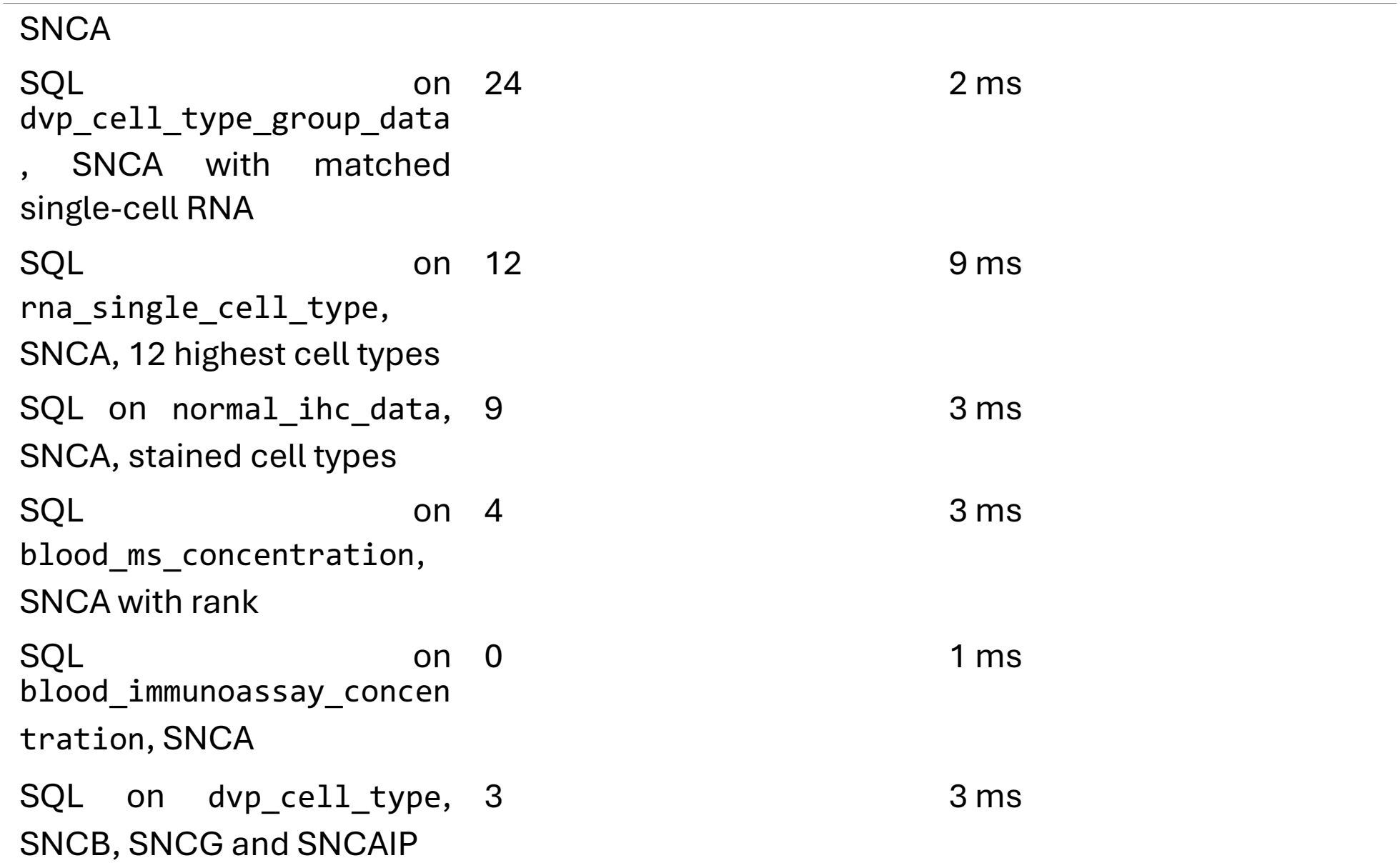
Commands and query times of the α-synuclein application (HPA version 26.0) Times of the script commands are wall-clock times and include Python start-up. Times of the SQL queries are query times only. The two published tables were read with pandas.

**Appendix Table S4.** Commands and query times of the hepatocellular carcinoma application (HPA version 26.0) Times of the script commands are wall-clock times of the command run within the Python process of the script and exclude Python and uv start-up. Times of the SQL queries are query times only.

| Command or query | Time |
|---|---|
| hpa.py info | 0.113 s |
| Table of proteins that differ between the regions, read with pandas | 56 ms |
| SQL on proteinatlas, dvp_cell_type, rna_single_cell_type and normal_ihc_data (single statement) | 87.3 ms |
| careful.py (blood content index per cell type) | 0.462 s |
| pandas, percent tables per direction (descriptive) | 0.417 s |
| de_hpa_annotation.py, whole run (without uv and Python start-up) | 1.69 s |

